# Interactome and evolutionarily conserved molecular properties of the multi-Tudor domain scaffold protein in the large germ granule of the wasp *Nasonia vitripennis*

**DOI:** 10.64898/2026.12.21.775934

**Authors:** Kabita Kharel, Samuel J. Tindell, Allie Kemph, Ethan Hackney, Jeremy A. Lynch, Alexey L. Arkov

**Affiliations:** Department of Biological Sciences, Murray State University, Murray, KY 42071; Department of Biological Sciences, University of Illinois at Chicago, Chicago, IL 60607

## Abstract

Large multi-domain scaffold proteins play major roles in functional organization of molecular hubs which integrate diverse components into functional subcellular structures and organelles. In particular, scaffold proteins with multiple Tudor domains are invariably found in germ cells of many different animals where they are incorporated into membraneless organelles (germ granules) composed of proteins and RNA required for germline development. In many cases, Tudor scaffolding interactions are mediated by Tudor domain binding to methylated amino acids of other proteins within germ granules. In the wasp *Nasonia vitripennis*, Tudor is a component of an unusually large, solitary germ granule referred to as the oosome. This structure is unusual in comparison to other germ granules, including from the close insect relative *Drosophila*, where germ granules are numerous and small. Tudor domains of Tudor scaffold protein sequences are highly divergent between *Nasonia* and *Drosophila*, and it is not clear whether or to what degree the molecular divergence correlates to differences in function and interactions of the distinct Tudor proteins in the context of morphologically diverse germ granules. In this work, we found that Tudor scaffolds across Metazoa have common clustering of negatively charged domains at the C-terminus. Consistent with this clustering, our super-resolution microscopy imaging data suggest that there may be non-random distribution of Tudor scaffolds in germ granules. In addition to similarities in the molecular organization of Tudor domains in different organisms, our identification of *Nasonia* Tudor interactome suggests that there are evolutionarily conserved functional commonalities even among morphologically distinct germ granules, including the importance of translational control and association with Piwi family proteins.

## Introduction

Molecular scaffolds are central drivers of cellular organization and cellular signaling (Good *et al*., 2011). To enable and regulate these fundamental aspects of cellular life, the protein scaffolds utilize specific modules for recruiting partner molecules to assemble subcellular structures with specific functions. In particular, germ cells of many different animals have scaffold proteins which contain multiple Tudor (Tud) domains (Arkov and Ramos, 2010). These proteins are assembled into membraneless organelles (biomolecular condensates), collectively referred to as germ granules, which are composed of RNA and proteins required for germline development (Voronina *et al*., 2011; Gao and Arkov, 2013; Phillips and Updike, 2022; Pamula and Lehmann, 2024; Hakes and Seydoux, 2026). Typically, Tud domains are viewed as protein-protein interaction modules since in many cases they were shown to interact with methylated arginines or lysines (Simcikova *et al*., 2023). However, Tud domains are quite versatile in their molecular interactions and, in some organisms, they are known to bind to RNA (Bauer *et al*., 2019).

Despite their similar size (∼60 amino acids) and tertiary structure, which mainly shows a β-barrel, canonical Tud domains are diverse in their amino acid sequences within the same multi-domain protein and also between different Tud scaffold homologs (Tindell *et al*., 2025). Consistent with this diversity, it was shown that, in the fruit fly *Drosophila*, different Tud domains play non-redundant roles during the assembly of germ granules and formation of primordial germ cells (Arkov *et al*., 2006; Tindell *et al*., 2025).

In addition, there are known differences in the size and general morphology of germ granules in different organisms, which may be caused partly by molecular differences in Tud scaffolds in germ granules. Two extreme examples of morphological differences of germ granules are provided by *Drosophila* and the wasp *Nasonia vitripennis*. Specifically, in *Drosophila* there are multiple small (∼500 nm) germ granules assembled in posterior pole cytoplasm of the egg referred to as polar granules (Mahowald, 2001). Conversely, in *Nasonia* there is a single homologous organelle, called oosome, which is about 40 times larger than a polar granule in *Drosophila* (Quan et al., 2019; Kharel et al., 2024; Kemph et al., 2025). Although there is a dramatic morphological difference in germ granules in the wasp and fly, Tud scaffolds are required for their assembly in both organisms (Boswell and Mahowald, 1985; Lynch *et al*., 2011).

In this work, we asked whether diverse Tud scaffolds from *Nasonia* and other organisms share molecular features in domain organization and interactomes, which might provide a new rational for their ubiquitous use during the assembly of germ granules in different organisms. Overall, our data uncover novel molecular signatures in Tud domains which have been evolutionarily conserved in Tud scaffolds. Also, our results provide evidence for the highly conserved significance of translational control and Tud-Piwi protein interaction in the morphologically diverged germ granule of the wasp.

## Results

### Tudor protein homologs show clustering of negatively charged Tudor domains at the C-terminus

*Nasonia* and *Drosophila* Tud scaffolds contain 10 and 11 canonical Tud domains respectively (Fig. 1) and the prototypical fly Tud was thought to have the highest number of Tud domains among studied organisms. However, more recently, some Cnidaria were reported to have up to 19 Tud domains in the same protein (Piccinini *et al*., 2025). Consistent with the remarkably high number of Tud domains in Cnidaria, upon looking at the annotated cnidarian sequences we were able to identify a Tud protein from a cnidarian *Nematostella vectensis* (Starlet sea anemone), which contains 15 Tud domains (Fig.1).

**Fig. 1.**
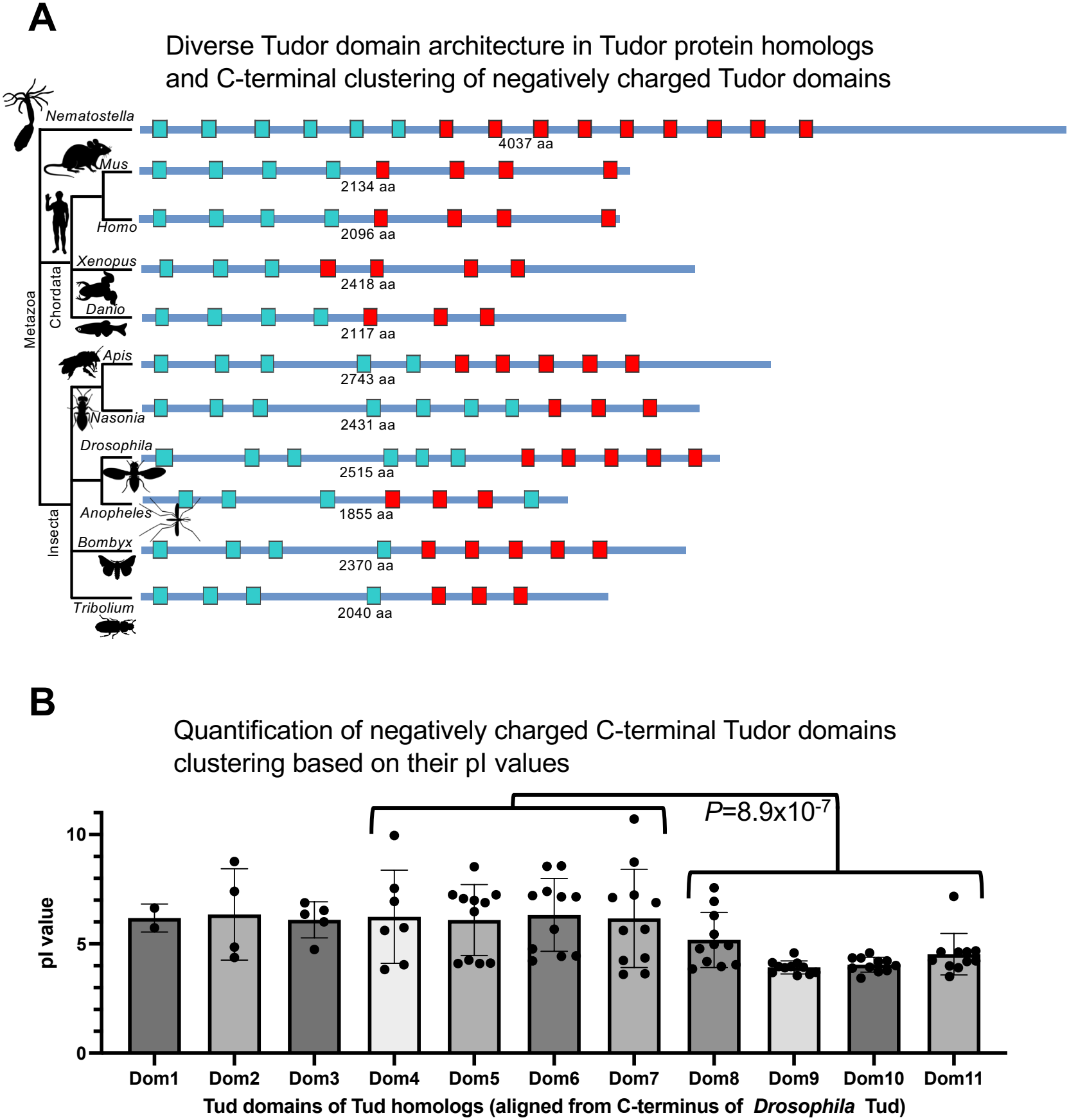
Multi-Tudor domains protein homologs from different organisms show common clustering of negatively-charged C-terminal Tudor domains. (A) Diagram of multi-Tud domains protein homologs indicating the size of each protein and exact location of canonical Tud domains (squares). While amino acid sequences of Tud domains show a high degree of variation, there is a common clustering of C-terminal Tud domains that have low isoelectric point (pI) values (pI less than 5.5), which, therefore, will carry a net negative charge in a cell (indicated in red). (B) pI values of Tud domains from all proteins shown in (A) aligned from the C-terminus of *Drosophila* Tud protein, which contains 11 Tud domains. Therefore, the pI value of the most C-terminal domain of each protein is plotted together with domain 11 of *Drosophila* Tud and that of the domain prior to the last is plotted together with domain 10 of *Drosophila* Tud until all values are plotted for all *Drosophila* Tud domains and the corresponding existing domains of other proteins. Each bar corresponds to a mean pI value with standard deviation indicated. The difference between the lower average pI value of the last four C-terminal domains and the higher average pI value of the preceding four domains was statistically significant (unpaired two-tailed *t* test with Welch’s correction, *P*-value indicated). Public domain’s silhouette images of indicated organisms are from PhyloPic.

In addition to variation in the number of multiple Tud domains in Tud scaffolds, amino acid sequences of different Tud domains exhibit a high degree of variation. Therefore, we asked whether there are some other molecular features that are common in different Tud scaffolds which have been evolutionarily conserved. Interestingly, we found that all Tud scaffold protein representatives across Metazoa show C-terminal clustering of Tud domains that have low isoelectric point (pI) values (pI less than 5.5) and therefore, carry a net negative charge in the cell (Fig. 1).

### Clustering of N-terminal and C-terminal regions of Tud scaffold in germ granules

We hypothesized that the C-terminal clustering of Tud domains with a net negative charge may suggest that C-terminal regions of Tud scaffolds are assembled into germ granules forming a cluster and localization pattern that is different from that of N-terminal regions. If true, provided sufficient resolution, we might be able to detect non-random distribution of C-terminal clusters distinct from N-terminal clusters of Tud protein. Given the large size of *Drosophila* Tud (2515 amino acids) and availability of highly specific antibodies targeting the Tud’s N-terminus tagged with FLAG epitope in native *tud* locus (Tindell *et al*., 2020) and C-terminal regions containing the negatively charged cluster of the fly Tud domains 7-11 (Tindell *et al*., 2025), we employed FEAST (fluctuation-enhanced Airyscan technology) super-resolution microscopy approach (Wang *et al*., 2020a) to test this idea. This approach combined Zeiss Airyscan 2 super-resolution modality, which identifies physical location of fluorophores with high precision and signal-to-noise ratio, combined with further increase in resolution by SRRF (super-resolution radial fluctuations) methodology. The SRRF uses natural fluorescence fluctuations over time to see details beyond the optical resolution limit.

Using this microscopy technology, we were able to detect distinct C-terminal and N-terminal clusters of *Drosophila* Tud assembled in germ granules at posterior pole of the developing egg (Fig. 2). Importantly, in our experiments we did not attempt to image single Tud molecules, rather, under these conditions, the detectable fluorescence was the result of clustering (close location) of N-termini or C-termini of multiple Tud molecules assembled into germ granules. As expected, we also observed some colocalization (Pearson’s correlation coefficients (PCC) of 0.62) of fluorophores specific for these different regions of Tud molecules.

**Fig. 2.**
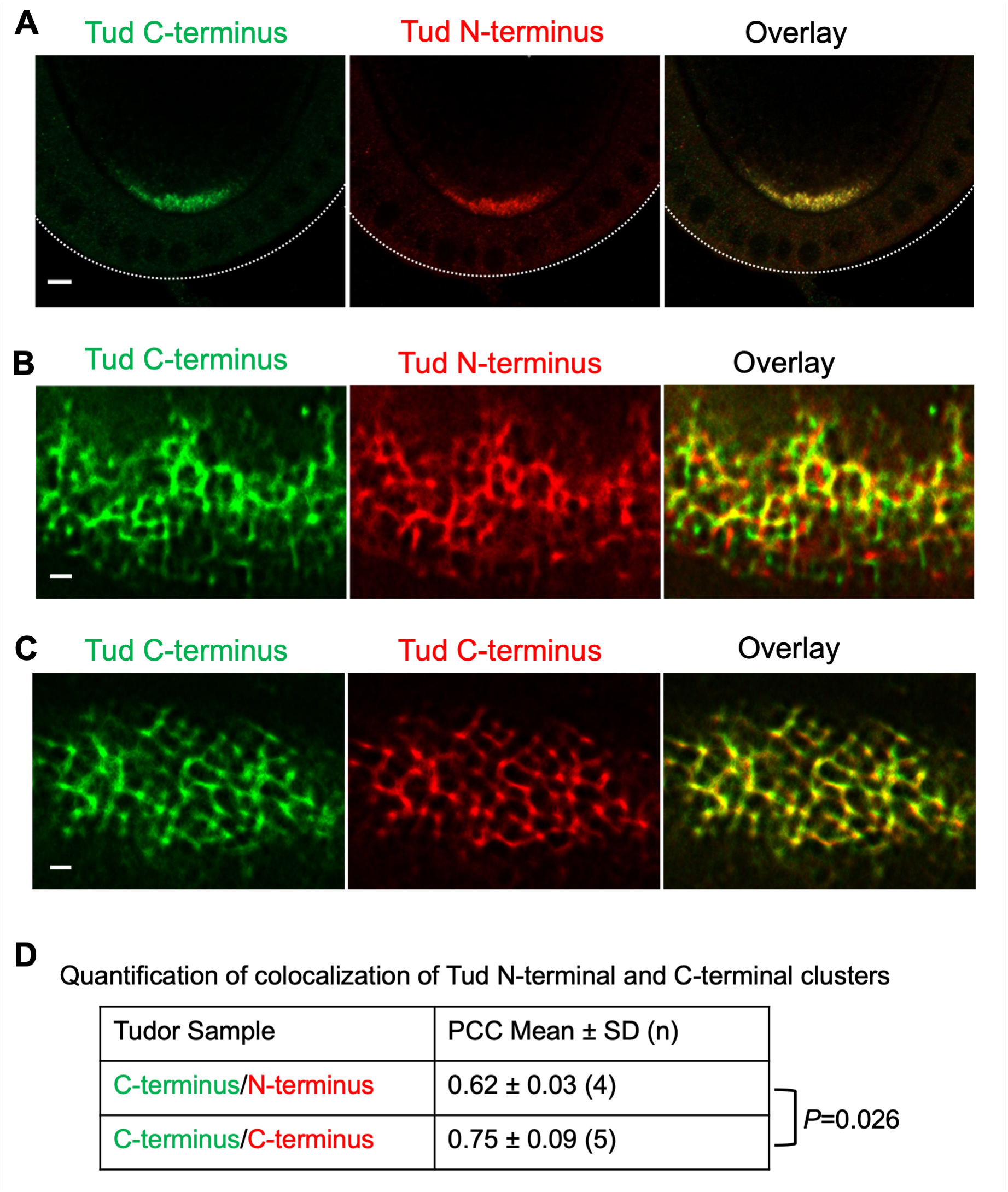
Clustering of Tudor N-terminal and C-terminal regions in *Drosophila* polar granules. (A) An optical section of posterior pole of *Drosophila* oocyte at mid-oogenesis immunostained with antibodies labeling Tud N-terminal (red) and C-terminal (green) regions. Tud is specifically assembled into polar granules in the germ plasm of the oocyte, surrounded by somatic follicle cells whose basal surface is outlined. (B) Airyscan-SRRF super-resolution optical section images showing a small area of germ plasm labeling Tud N-terminal (red) and C-terminal (green) regions. In addition to colocalization, there is apparent distinct clustering of N- and C-terminal regions of Tud protein in polar granules. (C) Control Airyscan-SRRF experiment which used anti-Tud C-terminal antibody and two different secondary antibodies with red and green fluorophores against the same anti-Tud antibody. Both fluorophores show significant colocalization in the polar granules. (D) Difference in Pearson’s correlation coefficients (PCC) quantified for multiple polar granules labeled with anti-Tud N-terminal and C-terminal antibodies or with just anti-Tud C-terminal antibody in control experiments is statistically significant. n, the number of biological replicates. Each biological replicate corresponds to quantification of an optical Airyscan-SRRF section of an entire germ plasm for a given oocyte, which contains multiple polar granules. For statistics, unpaired two-tailed *t* test was used, *P*-value is indicated. Scale bar is 5 µm (A), 0.5 µm (B, C).

### *Nasonia* Tudor interactome is enriched with translation components and RNA-binding proteins

Given the conservation of Tud protein scaffolds in Metazoa and of some molecular characteristics noted above, we asked whether there is conservation of Tud interactomes in germ granules that have dramatically different size and morphology such as the *Drosophila* polar granules and the *Nasonia* oosome. In particular, our previous research has identified Piwi protein Aubergine (Aub), translation components, RNA helicases and glycolytic enzymes in *Drosophila* Tud interactome (Thomson *et al*., 2008; Creed *et al*., 2010; Gao *et al*., 2015; Zheng *et al*., 2016; Vo *et al*., 2019; Wahiduzzaman *et al*., 2024). Therefore, in this work, we aimed at isolation of the Nv-Tud interactome to determine if, despite the extremely distinct morphology of the oosome, there would be significant conservation of the interactome components which could point to the common functional role of Tudor scaffolds in germ granules. To this end, using specific anti-Nv-Tud antibody and our crosslinking-IP-mass spectrometry methodology (Thomson *et al*., 2008; Zheng *et al*., 2016), we isolated interactome of Nv-Tud in this organelle from early *Nasonia* embryos (Fig. 3). In these experiments, 77 proteins were identified in co-IPs with Nv-Tud, and we found the highly significant enrichment of translational machinery including ribosomal proteins, translation factors, RNA-binding proteins, including Nv-Aub and RNA helicases, and protein chaperones (Fig. 3). Overall, despite the distinct morphology of the oosome there were significant evolutionarily conserved functional components present in Nv-Tud interactome.

**Fig. 3.**
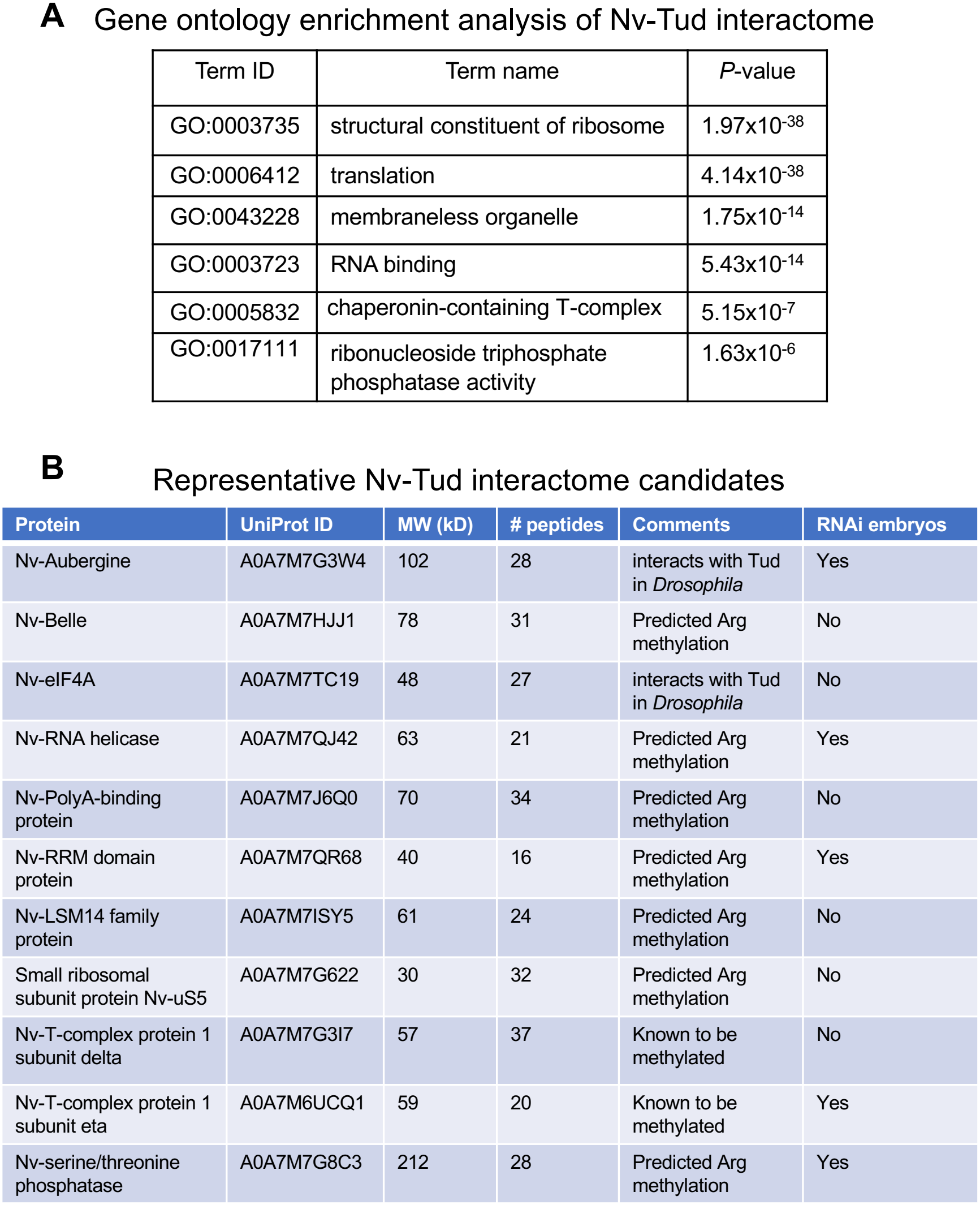
Nv-Tudor interactome is enriched with components of translation and RNA-binding proteins. (A) Gene ontology enrichment analysis of Nv-Tud interactome components isolated in co-immunoprecipitation experiments with anti-Nv-Tud antibody. (B) Specific Nv-Tud interactome candidates selected for further analysis based on their predicted or known methylation or known direct binding of the corresponding *Drosophila* homolog to Tudor. For each protein, UniProt ID, molecular weight and total number of peptides identified during mass spectrometry analysis of the Nv-Tud interactome are indicated. The ability to generate embryos using an RNAi knockdown methodology to further test the role of the candidate protein in the oosome assembly is listed in the last column.

### *Nasonia* Tudor interactome component Nv-Aubergine is required for the oosome assembly and highlights an evolutionarily conserved Piwi-Tud axis in different germ granules

Next, to prioritize Nv-Tud interactome proteins for further study, we analyzed the identified proteins with a MusiteDeep tool (Wang *et al*., 2020b) to predict methylated arginines in the candidate proteins since Tud protein domains in germline Tud scaffolds interact with methylated arginines (Arkov and Ramos, 2010; Liu *et al*., 2010), and selected 7 proteins predicted to contain methylated arginines (Fig. 3). We also included 4 additional proteins, based on their known interaction with Tud in flies (Nv-Aub, Nv-eIF4A) or previously established arginine methylation in the protein homologs (Nv-T-complex protein 1 subunit delta and eta) (Larsen *et al*., 2016) (Fig. 3).

Furthermore, to determine if identified Tud interactome candidates are essential for the oosome assembly, we aimed at generating and analysis of RNAi knockdowns for identified genes encoding the interactome candidates. Among these candidates, Nv-eIF4A and Nv-PolyA-binding protein knockdown pupae failed to eclose, therefore, no adult wasps could be generated, consistent with the more general contribution of these proteins to development rather than with their unique potential role in the oosome assembly. Also, Nv-Belle, Nv-LSM14 family protein, small ribosomal subunit protein Nv-uS5 and Nv-T-complex protein 1 subunit delta knockdown wasps were female-sterile and failed to produce eggs suggesting a role for these proteins in oogenesis in the wasp (Fig. 3).

One interactome protein that produced embryos after pRNAi, Nv-Aub, showed a strong effect on oosome assembly, where, instead of the highly organized and dense accumulation in the control oosome (Fig. 4 A,B), only broad, diffuse staining of Nv-Tud and Nv-Vas was detected (Fig. 4C). This result provides evidence for requirement of Nv-Aub for the oosome assembly and suggests an evolutionarily conservation of Tud-Piwi axis for functional assembly of morphologically distinct germ granules in different organisms.

**Fig. 4.**
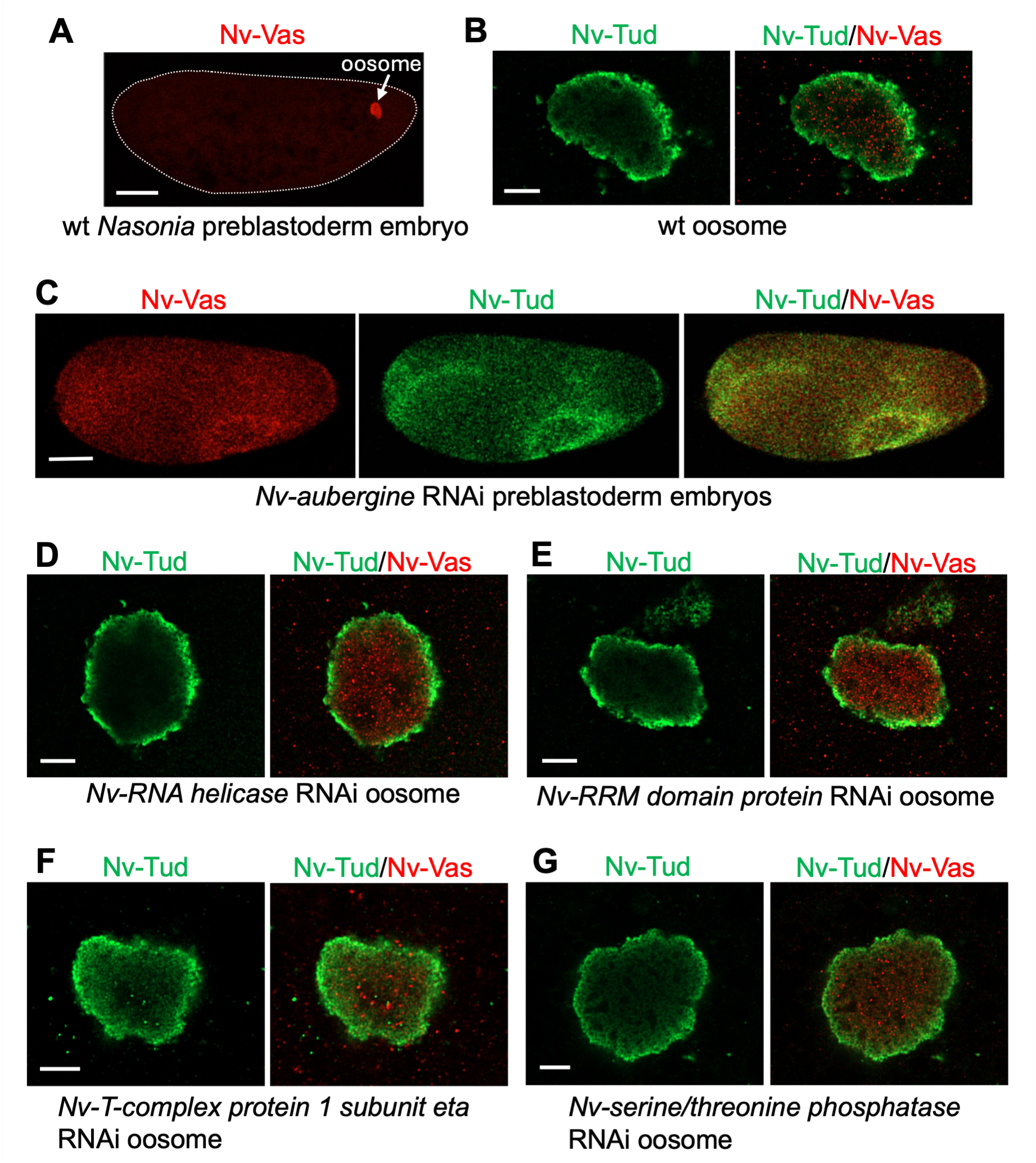
RNAi analysis of Nv-Tudor interactome components identifies Nv-Aubergine as an essential contributor to the oosome assembly. (A) An optical section of wild-type (wt) *Nasonia* early (preblastoderm) embryo showing oosome in the posterior half stained with anti-Nv-Vas antibody. (B) High-resolution optical sections of the oosome from wt preblastoderm *Nasonia* embryo showing normal distribution of Nv-Tud at the periphery (green) and Nv-Vas in the core of the oosome (red). (C) Embryos from *Nv-aub* RNAi knockdown wasps fail to assemble the oosome and often show nonhomogeneous distribution of Nv-Tud and Nv-Vas in different areas of the embryo. Total of 18 embryos were imaged. (D-G) Embryos from RNAi knockdown wasps specific for other Tud interactome candidates, indicated below images, show normal oosome and Nv-Tud and Nv-Vas distribution within the oosome. Scale bar is 50 µm (A, C) and 5 µm (B, D-G).

Among the remaining Nv-interactome proteins, Nv-RNA helicase, Nv-RRM domain protein, Nv-T-complex protein 1 subunit eta and Nv-serine/threonine phosphatase RNAi knockdown embryos showed normal oosome with characteristic localization of Nv-Tud at the periphery of the oosome (Fig. 4D-G). While these proteins appear not to have a critical role for the assembly and stability of the oosome structure, we do not exclude that they participate in other processes organized by the oosome as it establishes and regulates the development of the primordial germ cells.

## Discussion

In this work we explored evolutionarily conserved features of multi-Tud domain-containing protein scaffolds and their associated partners focusing on the Tud protein homolog from the wasp *Nasonia vitripennis* (Nv-Tud). In *Nasonia*, there is a single germ granule (oosome) (Lynch *et al*., 2011) that is exceptionally larger than homologous multiple polar granules in flies (Mahowald, 2001) or chromatoid body in mammals (Yokota, 2008). Despite the difference in size and morphology of germ granules in different animals, there are a conserved group of protein components of germ granules including Tud scaffolds and RNA helicases such as Vasa. However, there are clear molecular differences between these proteins and inclusion of novel components which are likely to contribute to differences in morphology of the granules (Kharel *et al*., 2024; Kemph *et al*., 2025). In particular, while similar to other animals, Nv-Tud contains multiple Tud domains, these domains are diverse in their amino acid sequences. Also, the number of Tud domains in Tud scaffolds varies across different animals, for example, with 7-11 domains in insects, 7-8 in vertebrates, and remarkably, reaching 15-19 domains in cnidarians (Piccinini *et al*., 2025) (Fig. 1).

Instead of conservation of Tud domains’ primary structures, here we found an interesting molecular commonality in Tud scaffolds across different animals, namely the C-terminal clustering of several Tud domains which have low isoelectric point (pI) values (pI less than 5.5) and thereby a net negative charge (Fig. 1). Consideration of proteins’ pI values may be helpful in exploring molecular interactions which may occur either within the protein itself or between the protein and its different interaction partners. Interestingly, specific to Tud domains, high pI value of 11.3 and RNA-binding properties were observed for Tud domain from cyanobacterial *Prochlorococcus*/*Synechococcus* Hyper-Conserved Protein (PSHCP) (Bauer *et al*., 2019). In this case, high pI value (net positive charge) of this cyanobacterial Tud domain was consistent with its observed binding with negatively charged RNA. In a similar vein, the C-terminal Tud domains clusters with overall negative charge may be an indication of their interaction with positively charged amino acids of partner proteins. Accordingly, C-terminal Tud domains 7-11 form this negatively charged cluster in *Drosophila* Tud protein, and the fragment containing just these domains was able to function in primordial germ cell formation and assemble into polar granules (Liu *et al*., 2010). Also, Tud domains from this fragment were able to associate with specific Tud protein partners in *Drosophila* (Liu *et al*., 2010; Ren *et al*., 2014; Vo *et al*., 2019; Wahiduzzaman *et al*., 2024).

In addition, the observed C-terminal clustering of Tud domains might facilitate the formation of separate clusters of different parts of Tud scaffolds in germ granules which may help organize specific functional subregions within the granules. Consistent with this idea, our super-resolution microscopy imaging data appear to support the formation of these N-terminal and C-terminal clusters of Tud scaffold in *Drosophila* polar granules arguing against their random distribution within the granules (Fig. 2). Future research and advanced microscopy and structural approaches will aim at testing if other Tud scaffold proteins, including Nv-Tud, have a non-random distribution within germ granules and whether the C-terminal Tud domains clusters assemble a specific functional molecular region within the granules in different organisms.

Our identification of Nv-Tud interactome reported here highlighted evolutionarily conserved Tud-Piwi axis in germ granules (Piccinini *et al*., 2025) as Tud scaffolds from other animals as diverse as flies and mice, associate with Piwi family proteins (Thomson *et al*., 2008; Vagin *et al*., 2009). Importantly, we showed that Nv-Aub is a component of the Nv-Tud interactome and it is absolutely required for the oosome assembly (Fig. 3, 4). Piwi proteins and their Piwi-interacting guide piRNAs are crucial players in silencing of transposable elements in germ cells and additionally, they have been shown to directly participate in translational control in germ granules (Aravin and Hannon, 2008; Arkov, 2018; Ramat *et al*., 2020). Accordingly, analysis of Nv-Tud interactome also revealed high enrichment of components of translation (Fig. 3) suggesting that, similar to polar granules in *Drosophila* (Chen *et al*., 2024; Ramat *et al*., 2024) the oosome is actively engaged in control of protein biosynthesis during early embryogenesis. Future research will determine how translational control mechanisms are realized in the unusual structure of oosome.

## Materials and Methods

### Analysis of Tud protein scaffolds from different organisms

Tud scaffold homologs and Tud domains were analyzed from the following organisms (UniProt IDs are provided after species names and canonical Tud domains (dom) amino acid position boundaries are indicated in parenthesis for every protein).

*Nematostella vectensis*, A7SJJ0 (dom1:62-120; dom2:274-335; dom3:508-567; dom4:717-776; dom5:920-978; dom6:1102-1160; dom7:1310-1369; dom8:1525-1583; dom9:1724-1782; dom10:1916-1974; dom11:2100-2158; dom12:2290-2348; dom13:2482-2540; dom14:2673-2731; dom15:2883-2941).

*Mus musculus*, P61407 (dom1:65-120; dom2:309-368; dom3:542-599; dom4:820-879; dom5:1038-1092; dom6:1358-1417; dom7:1570-1630; dom8:2026-2083).

*Homo sapiens*, O60522 (dom1:65-120; dom2:310-369; dom3:536-593; dom4:816-875; dom5:1033-1088; dom6:1352-1411; dom7:1567-1626; dom8:2026-2084).

*Xenopus tropicalis*, F6PM47 (dom1:82-137; dom2:319-378; dom3:545-602; dom4:787-851; dom5:1005-1061; dom6:1416-1474; dom7:1623-1681).

*Danio rerio*, F1R237 (dom1:62-118; dom2:291-350; dom3:527-584; dom4:757-816; dom5:974-1030; dom6:1282-1340; dom7:1485-1543).

*Apis mellifera*, A0A7M7MY05 (dom1:61-119; dom2:328-386; dom3:525-581; dom4:945-1003; dom5:1162-1221; dom6:1376-1433; dom7:1554-1611; dom8:1742-1802; dom9:1933-1991; dom10:2118-2176).

*Nasonia vitripennis*, A0A7M7QCB7 (dom1:58-112; dom2:300-357; dom3:488-549; dom4:986-1045; dom5:1202-1263; dom6:1415-1471; dom7:1593-1650; dom8:1781-1834; dom9:1971-2028; dom10:2194-2254).

*Drosophila melanogaster*, P25823 (dom1:65-134; dom2:454-511; dom3:638-694; dom4:1060-1120; dom5:1199-1253; dom6:1352-1412; dom7:1660-1713; dom8:1837-1893; dom9:2021-2077; dom10:2207-2264; dom11:2390-2446).

*Anopheles gambiae*, A0A1S4GXS4 (dom1:163-222; dom2:352-408; dom3:781-841; dom4:1066-1125; dom5:1273-1330; dom6:1470-1529; dom7:1672-1734).

*Bombyx mori*, A0A8R2LXM0 (dom1:54-114; dom2:373-431; dom3:559-617; dom4:1032-1091; dom5:1228-1285; dom6:1416-1473; dom7:1607-1666; dom8:1791-1849; dom9:1975-2033).

*Tribolium castaneum*, D6WEA3 (dom1:56-116; dom2:276-334; dom3:464-523; dom4:992-1050; dom5:1276-1335; dom6:1452-1512; dom7:1634-1692).

### Isolation of Nv-Tud interactome

Approximately 500 *Nasonia* embryos, aged 0-6 hours, were collected in 1.5 mL microcentrifuge tubes containing phosphate-buffered saline (PBS) supplemented with 0.1% Triton X-100 (PBT). Following collection, the PBT solution was carefully removed and the embryos were then incubated in a lysis buffer [1X PBS, 10% glycerol, 1 mM phenylmethanesulfonyl fluoride (PMSF), 1X protease inhibitor cocktail (EDTA-free)], for 10 minutes at room temperature (RT).

Embryos were lysed using hand-held RNase-free pellet pestles (Fisherbrand™) and the resulting lysate was centrifuged at 10,000 RPM for 10 minutes at 4 ºC to separate the cellular debris from the soluble proteins. The protein concentration of the lysate was quantified using the Bradford protein assay.

The crosslinker BM(PEG)_3_, [1,11-bismaleimidotriethylene glycol] was used at a concentration of 300 µg per 10 mg/mL of total protein concentration in the lysate. Crosslinking was carried out for 30 minutes with continuous mixing at RT, followed by a 4-hour incubation at 4 ºC. Subsequently, 2% Triton X-100 was added to the crosslinked protein solution.

Subsequently, the crosslinked lysate was divided into two equal portions in separate 1.5 mL microcentrifuge tubes. For Nv-Tud IP, the lysate was mixed with rabbit anti-Nv-Tud antibody (Kharel *et al*., 2024), while the control group received pre-immune sera (at a 10X concentration relative to the anti-Nv-Tud antibody). The final volume for both conditions was adjusted to 500 µL with ThermoFisher wash buffer (Thermo Scientific, cat # 88805). The mixtures were incubated overnight at 4 ºC with gentle mixing.

The following day, 25 µL of Protein A/G magnetic beads were added to each tube containing the crosslinked lysates. The mixtures were incubated for 2 hours at RT to allow for the binding of protein complexes to the beads. After incubation, the beads were washed, and the proteins bound to the beads were eluted according to the manufacturer’s instructions for the Pierce Crosslink Magnetic IP/Co-IP Kit (Thermo Scientific, cat # 88805).

The eluted proteins were separated using SDS-PAGE and subsequently stained with Coomassie Blue dye. The gel was destained with water to visualize protein bands. A distinct crosslinked protein complex band was observed well above 275 kDa (the expected size of the uncrosslinked Nv-Tud). This band, along with the corresponding region from the control (crosslinked lysate with pre-immune sera), was excised from the gel and submitted to the IDeA National Resource for Quantitative Proteomics at University of Arkansas for Medical Sciences (Little Rock, AR), for mass spectrometry identification of proteins. Both Nv-Tud and corresponding pre-immune sera control crosslinking-IP-mass spectrometry experiments were conducted in four biological replicates (eight experiments total).

### Gel-Based MS/MS Analysis – Orbitrap Fusion

Each SDS-PAGE gel band was subjected to in-gel trypsin digestion as follows. Gel segments were destained in 50% methanol (Fisher), 50 mM ammonium bicarbonate (Sigma-Aldrich), followed by reduction in 10 mM Tris[2-carboxyethyl]phosphine (Pierce) and alkylation in 50 mM iodoacetamide (Sigma-Aldrich). Gel slices were then dehydrated in acetonitrile (Fisher), followed by addition of 100 ng porcine sequencing grade modified trypsin (Promega) in 50 mM ammonium bicarbonate (Sigma-Aldrich) and incubation at 37 °C for 12-16 hours. Peptide products were then acidified in 0.1% formic acid (Pierce). Tryptic peptides were separated by reverse phase XSelect CSH C18 2.5 µm resin (Waters) on an in-line 150 x 0.075 mm column using a nanoAcquity UPLC system (Waters). Peptides were eluted using a 60 min gradient from 98:2 to 65:35 buffer A:B ratio. [Buffer A = 0.1% formic acid, 0.5% acetonitrile; buffer B = 0.1% formic acid, 99.9% acetonitrile.] Eluted peptides were ionized by electrospray (2.4 kV) followed by MS/MS analysis using higher-energy collisional dissociation (HCD) on an Orbitrap Fusion Tribrid mass spectrometer (Thermo) in top-speed data-dependent mode. MS data were acquired using the FTMS analyzer in profile mode at a resolution of 240,000 over a range of 375 to 1500 m/z. Following HCD activation, MS/MS data were acquired using the ion trap analyzer in centroid mode and normal mass range with precursor mass-dependent normalized collision energy between 28.0 and 31.0. Proteins were identified by database search using Mascot (Matrix Science) with a parent ion tolerance of 3 ppm and a fragment ion tolerance of 0.5 Da. Scaffold (Proteome Software) was used to verify MS/MS based peptide and protein identifications. Peptide identifications were accepted if they could be established with less than 1.0% false discovery by the Scaffold Local FDR algorithm. Protein identifications were accepted if they could be established with less than 1.0% false discovery and contained at least 2 exclusive unique peptides for each of the proteins in each of the three out of four biological replicates. The reported proteins were never identified in four control biological replicates (pre-immune sera samples). Protein probabilities were assigned by the Protein Prophet algorithm (Nesvizhskii *et al*., 2003).

### Immunohistochemistry

For experiments shown in Fig. 2, ovaries were dissected from *Drosophila* line which has **N**-terminally FLAG-tagged Tud expressed from native *tud* locus (Tindell *et al*., 2020) and then fixed and immunostained with mouse anti-FLAG antibody (Millipore Sigma) and rabbit anti-Tud antibody specific for Tud domains 7-11 region of *Drosophila* Tud (Tindell *et al*., 2025) as previously described (Navarro *et al*., 2004).

For characterization of Nv-Tud interactome candidates, RNAi knockdowns of the corresponding genes were generated as reported earlier (Lynch and Desplan, 2006). *Nasonia* embryos were immunostained with guinea pig anti-Nv-Vas Long isoform and rabbit anti-Nv-Tud antibodies according to previously described procedure (Kharel *et al*., 2024).

### Microscopy

Imaging was done using a Zeiss LSM 980 laser scanning confocal microscope with Airyscan 2 super-resolution module. Specifically for SRRF, the optimal optical section was chosen and at least 100 frames were acquired in SR mode with zoom optics set to around 5x. Following acquisition, Airyscan processing was done in ZEN software followed by SRRF Analysis in Fiji using the NanoJ-SRRF Plugin. The settings for Ring Radius and Radiality Magnification were 0.5 and 5 respectively. Colocalization analysis was carried out on the SRRF Images using the Coloc 2 module in Fiji with threshold regression set to Costes, PSF of 4.0, and Costes Randomization of 10. The colocalization analysis was done using a carefully drawn region of interest (ROI) around the entire germ plasm region.

## Acknowledgements

We thank IDeA National Resource for Quantitative Proteomics at University of Arkansas for Medical Sciences (Little Rock, AR) for mass spectrometry work. This study was supported by grants from the National Institute of General Medical Sciences (R01GM129153 to J.A.L. and A.L.A.) and the National Science Foundation (MCB-2130162 to A.L.A.) Also, this work was supported by a grant from the National Institute of General Medical Sciences (P20GM103436).

## Notes

### Competing Interest Statement

The authors have declared no competing interest.

